# Genomic characterisation of long-term continuity in ancient Central Asian sheep from the Bronze Age to Antiquity

**DOI:** 10.64898/2026.12.16.774155

**Authors:** Germán Hernández-Alonso, André Elias Rodrigues Soares, Nikolaus Boroffka, Kai Kaniuth, Leonid Sverchkov, Norbert Benecke, Oskar Schröder, Torsten Günther

## Abstract

The genetic history of domestic sheep in Central Asia remains poorly understood despite the region’s importance as a major historical crossroads in Eurasia. We analyse 55 newly generated sheep genomes from southern Uzbekistan, dating from the Late Bronze Age to Antiquity (∼2000–280 BC), alongside publicly available ancient and modern genomes. The results reveal limited genetic differentiation among Uzbek sheep populations over time, suggesting substantial population continuity despite major cultural transitions. Ancient Uzbek sheep show greater genetic affinity to Chalcolithic Iranian sheep than to earlier Neolithic populations, consistent with a spread of early Middle Eastern sheep lineages during the Bronze Age. Despite a strong relationship between ancient Uzbek sheep and modern East Asian breeds, temporal analyses reveal that modern Asian breeds show increasing genetic affinity to ancient Iranian sheep after the Iron Age. This pattern may reflect intensive breeding practices in the Middle East and long-range livestock exchange potentially due to increased connectivity during the Mongol period. The magnitude of this shift differs between Northeastern, South Asian and Southeast Asian breeds, suggesting distinct regional histories. Our findings demonstrate the power of ancient genomics for reconstructing livestock population history and reveal links between human mobility, cultural transitions, and sheep husbandry across Eurasia.

## Introduction

Sheep (*Ovis aries*) were domesticated approximately 10,000 years ago in the western Fertile Crescent or eastern Anatolia [1–5]. Following domestication, sheep became one of the most important livestock species, providing not only meat and hides but also secondary products such as milk, manure, and fibre [6]. Consequently, sheep were distributed by humans across much of Eurasia during the Neolithic expansions. Recent studies have shown that the eastward dispersal was relatively rapid, reaching Central Asia by approximately 6,000 BC [7] and East Asia around 1,500 years later [8,9].

Genetic evidence indicates that after the initial Neolithic sheep expansion, genetically distinct lineages spread across Eurasia during the Bronze Age (BA) and later, largely replacing earlier-established sheep populations [10–12]. These new lineages were likely selected for traits associated with secondary production, including wool and fat-tail phenotypes. Iconographic and archaeological evidence suggest an increase in wool exploitation in Southwest Asia during the fourth and third millennia BC [13,14], as well as the earliest records of well-developed woolly coat and fat-tailed sheep in Mesopotamia during the same period [1]. Interestingly, recent ancient DNA studies have identified a BA genetic turnover in European sheep populations, although this appears to be associated primarily with migrations from the Pontic–Caspian Steppe rather than Southwest Asia [3,5].

In contrast to European sheep populations, a subsequent process of genetic homogenisation appears to have occurred across Asia, particularly among northern Chinese sheep populations [15,16]. This demographic event has been associated with the development of the Silk Road and the Mongol period [16]. However, Daly et al. [3] reported substantial temporal continuity in the Asian sheep gene pool from the Neolithic onwards based on the analysis of ancient sheep genomes from Southwest and Central Asia.

Central Asia has been one of the main corridors of cultural exchange between East and West Asia since prehistoric times, allowing the movement of animals, technologies, and ideas [17–19]. For that reason, the region is essential for understanding the dispersal and evolution of domestic sheep populations through time. Furthermore, expansion routes into Asia cross territories where wild sheep still exist today, providing opportunities for both intentional and unintentional interbreeding with domestic flocks. Evidence from Central Asia has provided insights into the history of sheep populations in the region. For instance, the comparison of endogenous retrovirus insertions and mitochondrial genomes from 18 ancient sheep from southern Uzbekistan and 20 modern breeds from the same region showed a decline in the diversity of these markers from the BA to the Iron Age (IA), accompanied by an increase in the proportion of variants common in modern Middle Eastern breeds [20]. These results seem to be consistent with a spread of a Middle Eastern sheep lineage into Central Asia during the third millennium BC.

Despite the importance of Central Asia in the history of sheep dispersal, relatively few ancient sheep genomes have been generated from this region, as well as from East Asia (n = 7), compared with more than 150 from Europe and Southwest Asia [3,5]. The limited amount of available ancient genomic data restricts the understanding of the evolutionary history of domestic sheep at a regional scale, hindering the identification of other possible demographic processes. For example, it remains unclear whether expansions associated with Pontic–Caspian Steppe populations, which have been shown to influence the European sheep gene pool during the BA [3], also contributed to shaping sheep populations in Central Asia.

In this study, we focus on sheep remains recovered from six archaeological sites in the Surkhandarya Region of Uzbekistan (figure 1), a territory that formed part of the ancient region of Bactria. The sites are located around the modern towns of Sherabad and Bandykhan/Bandixon, near the southern edge of the Baysun Basin, on the southwestern margins of the Pamir-Alay mountain system, a key corridor linking Central Asia with modern-day China. In total, we generated genomic data from 59 ovicaprid remains dating from the Late Bronze Age (LBA), Early Iron Age (EIA), Middle Iron Age (MIA), Late Iron Age (LIA), and Antiquity (ca. 2000–280 BC). These specimens span a period associated with the transition from the Bactro-Margiana Archaeological Complex (BMAC) to the Yaz Culture, increasing steppe pastoralist influence in the region, the rise and fall of the Achaemenid Persian Empire, and the beginning of the Hellenistic period following the conquest of the region by Alexander the Great [21].

**Figure 1.**
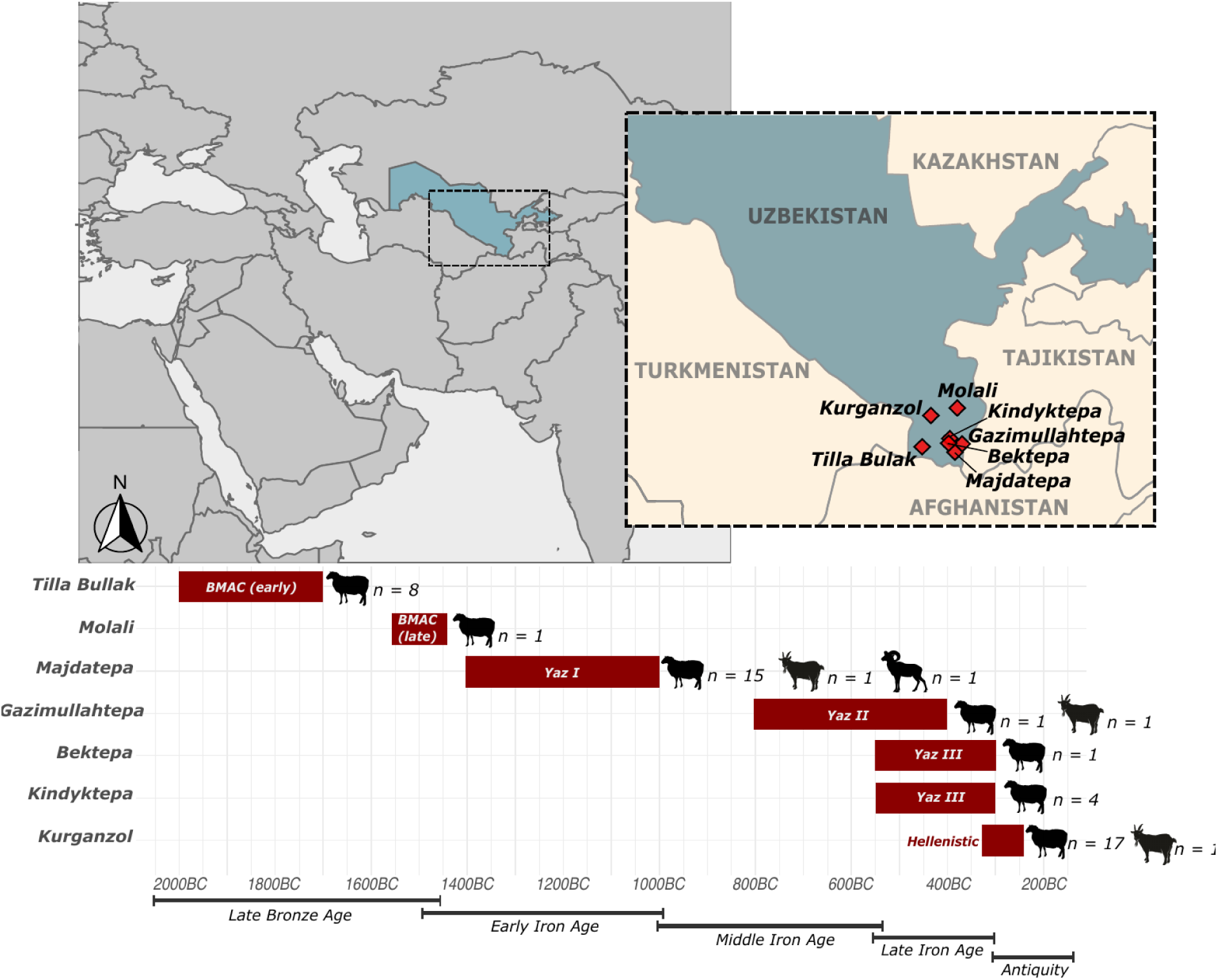
Geographical and chronological sampling overview. (Upper) Geographical locations of the archaeological sites from which ovicaprid remains were recovered. (Lower) Archaeological sites chronology. Red bars indicate the estimated time range of each site, with the corresponding cultural phases indicated within or adjacent to the bars, while the broader chronological periods are shown at the bottom of the timeline. Animal symbols indicate the number of remains with taxonomic identification (sheep, goat, or argali) at each site.

Putting this time series of Central Asian (CA) sheep into context with further Asian sheep genomes, we investigate the potential introgression from wild ancestors as well as shifts in the gene pool that could be attributed to gene flow from other geographic regions. Consequently, we demonstrate the value of temporal genomic data for detecting local demographic processes and emphasise the deep entanglement of human and domestic animal evolution and co-dispersal, as has been repeatedly demonstrated through aDNA studies [3,22,23].

## Methods

### Archaeological sites

The analyzed remains were excavated at six archaeological sites: (1) The settlement of Tilla Bulak was founded in the early phase of the LBA (∼1950 BC) and belongs to the regional Sapalli group of the BMAC. (2) Molali (∼1550-1450 BC) belongs to the last phase of the BMAC [24,25]. The dominant BMAC ceramics are complemented by some elements indicating contacts with the steppe Begazi-Dandybay culture and the Culture of Archaic Dehistan from northeastern Iran and southwestern Turkmenistan [26]. (3) Majdatepa (∼1400-1000 BC) consists of a citadel and a lower surrounding mound. It belongs to the Yaz I and Yaz II cultures. The Yaz I materials indicate possible connections to other cultures from Xinjiang in western China. (4) Gazimullahtepa (∼800-400 BC) consists of a citadel mound and a large settlement area. The ceramics found at the site are characteristic of the Yaz II period. (5) Bektepa and Kindyktepa (∼550-328 BC) belong to a single archaeological site. Bektepa is a rectangular fortress and Kindyktepa was identified as a single monumental building, interpreted as an early Zoroastrian fire-temple. These buildings functioned mainly during the Yaz III period, associated with the inclusion of this region into the Achaemenid Empire [21,27–29]. (6) Kurganzol (∼328-280 BC) consists of a fortress of Greek foundation, and it was presumably left after having fulfilled its role as rearguard for Alexander’s campaign. Found hand-made pottery likely indicates the presence of a local population, while the horse butchering evidence may indicate Scythian-Massagetae mercenaries from the steppes, known to have served in Alexander’s campaigns [30,31]. More details on the archaeological sites are available in the supplementary materials.

### Laboratory procedures and data processing

87 ovicaprid right humerus bone fragments were processed for DNA extraction following the Rohland et al. [32] protocol in a specialised aDNA facility. DNA was recovered from 59 samples. Blunt-end, double-stranded Illumina DNA sequencing libraries were prepared as described in Meyer & Kircher [33], and subsequently sequenced on a NovaSeq 6000 Illumina DNA sequencer. Nine specimens from six different archaeological sites were radiocarbon dated. The resulting dates were calibrated using IOSACal v.0.4.1 (https://zenodo.org/records/1243291) (table S1).

Sequence reads were processed using the nf-core/eager v.2.4.7 pipeline [34]. This included trimming of the sequence adapter, read alignment to the domestic sheep reference genome (ARS-UI_Ramb_v2.0) using the BWA v.0.7.17 *aln* algorithm [35], discarding unmapped reads, quality filtering, PCR duplicate removal, and nucleotide misincorporation and DNA fragmentation estimates.

For taxonomic identification, the quicksand v.3.1 [36] pipeline, designed for taxonomic classification of mammalian mitochondrial DNA in ancient samples, was implemented. A reference database was generated using the quicksand-build tool, including all available mitochondrial reference data for the families Bovidae, Cervidea and Moschidae. Three samples identified as *Capra sp*. were excluded from the population genomic analyses.

The biological sex of the newly generated genomes were identified using the Rx_identifier R script modified for the sheep karyotype [37]. This tool designates biological sex based on the ratio of sequencing reads mapping to the X chromosome relative to the autosomes.

Finally, mitochondrial haplogroups were defined using MitoToolPy [38] using consensus sequences generated with ANGSD v0.933 [39] *dohaplocall* function. Mitochondrial genomes with at least 1X depth of coverage were included in this analysis. Consensus sequences were aligned using MAFFT v.7.407 [40] G-INS-i algorithm, and used as input in MitoToolPy.

A detailed description of the implemented methods can be found in the supplementary material.

### Additional dataset

Ancient and modern publicly available sheep genomes were used to create a complementary dataset to our ancient CA sheep (table S2). The dataset includes 88 worldwide modern sheep landraces and improved breeds [41–44]. Furthermore, 51 ancient sheep genomes were included, spanning from the Neolithic to the Medieval periods [3,7,11,45–47]. Finally, genomes from urial (*O. vignei*), argali (*O. ammon*), snow sheep (*O. nivicola*), and Asiatic Mouflon (*O. gmelini*) were included, as well as 2 goats used as outgroups (*C. hircus*) [41–44,48–50] (table S2). The dataset was mainly focused on available Asian samples.

### Reference SNP panel

To maximise variant recovery in the low-depth ancient sheep genomes, a reference SNP (single-nucleotide polymorphism) panel was generated using the high-quality modern genomes in the dataset. SNPs were called using a pseudo-haploid approach, which randomly samples one allele per site per individual, using the ANGSD function *-dohaplocall 1* with the next parameters: *-doCounts 1*, *-minMinor 2*, *-maxMis 10*, *-C 50*, *-baq 1*, *-minMapQ 30*, *-minQ 20*, *-uniqueOnly 1*, *-remove_bads 1*, *-only_proper_pairs 1*, *-skipTriallelic 1*, *-doMajorMinor 1*, *-GL 2*. Transitions, commonly found in aDNA due to DNA damage, were removed (*-rmTrans 1*). After removing variants with minor allele frequency lower than 0.01 (--maf) and all sites with missingness (--geno) using PLINK [51], the dataset was reduced from 21,727,800 transversion sites to 5,072,513.

### Principal Component Analysis

To explore the population structure and genetic affinities of the ancient CA sheep relative to modern and ancient sheep, PCA was performed using smartpca from EIGENSOFT v.7.2.1 package [52]. Principal components were calculated from the modern high-quality genomes, and the ancient genomes were projected onto the resulting axes. Least-squares projection (*lsqproject*) and shrinkage regularisation (*shrinkmode*) were enabled, a fixed seed was used, and PCA components with an r^2^ threshold of 0.4 were removed. To ensure common sites across all samples, SNPs identified in the modern reference panel were used to call variants in the ancient sheep genomes using ANGSD (*-doHaploCall 1*, *-doCounts 1*, *-doMajorMinor 3*). The resulting ancient dataset was merged with the modern dataset and then pruned for linkage disequilibrium (LD) using PLINK (*--indep-pairwise 5000 25 0.4*). The final dataset contains 2,728,889 transversion sites.

### Ancient CA ovid genetic affinities

Three sets of outgroup *f_3_*-statistics tests were implemented in ADMIXTOOLS v.7.0.2 [53] to explore the genetic affinity between the ancient CA ovids and the rest of the genomes in the dataset by measuring the shared genetic drift. The merged dataset from previous LD pruning was used as input. The goats were used as an outgroup in all analyses, and modern sheep were grouped by landrace or breed.

(1) A test in the form *f_3_*(outgroup, AMAD013, wild sheep) was performed to confirm the taxonomic designation of the sample AMAD013, which clustered with the Asiatic mouflons in the PCA plot (figure 2). The obtained *f* values indicated a strong affinity between AMAD013 and the argali included in our dataset (figure S1). (2) A set of tests in the form *f_3_*(Outgroup, ancient CA sheep, modern/ancient sheep) was implemented to explore the genetic affinity of each ancient CA sheep from different archaeological periods (LBA, EIA, LIA and Antiquity) and the rest of the genomes in our dataset. All CA individuals belonging to the same period and archaeological site were grouped into a single population. Due to the closer affinity between ancient CA sheep and Asian sheep (figure S2, S3), only *f* values obtained for Asian sheep tests were compared by plotting different paired periods using scatter plots to identify differences in shared genetic drift and assess temporal shifts in the genetic composition. (3) Based on the results obtained from the previously described outgroup *f_3_*-statistics tests, an additional analysis was performed in the form *f*₃(outgroup, ancient CA sheep, modern Asian sheep). For this analysis, all ancient CA sheep individuals were grouped into a single population.

**Figure 2.**
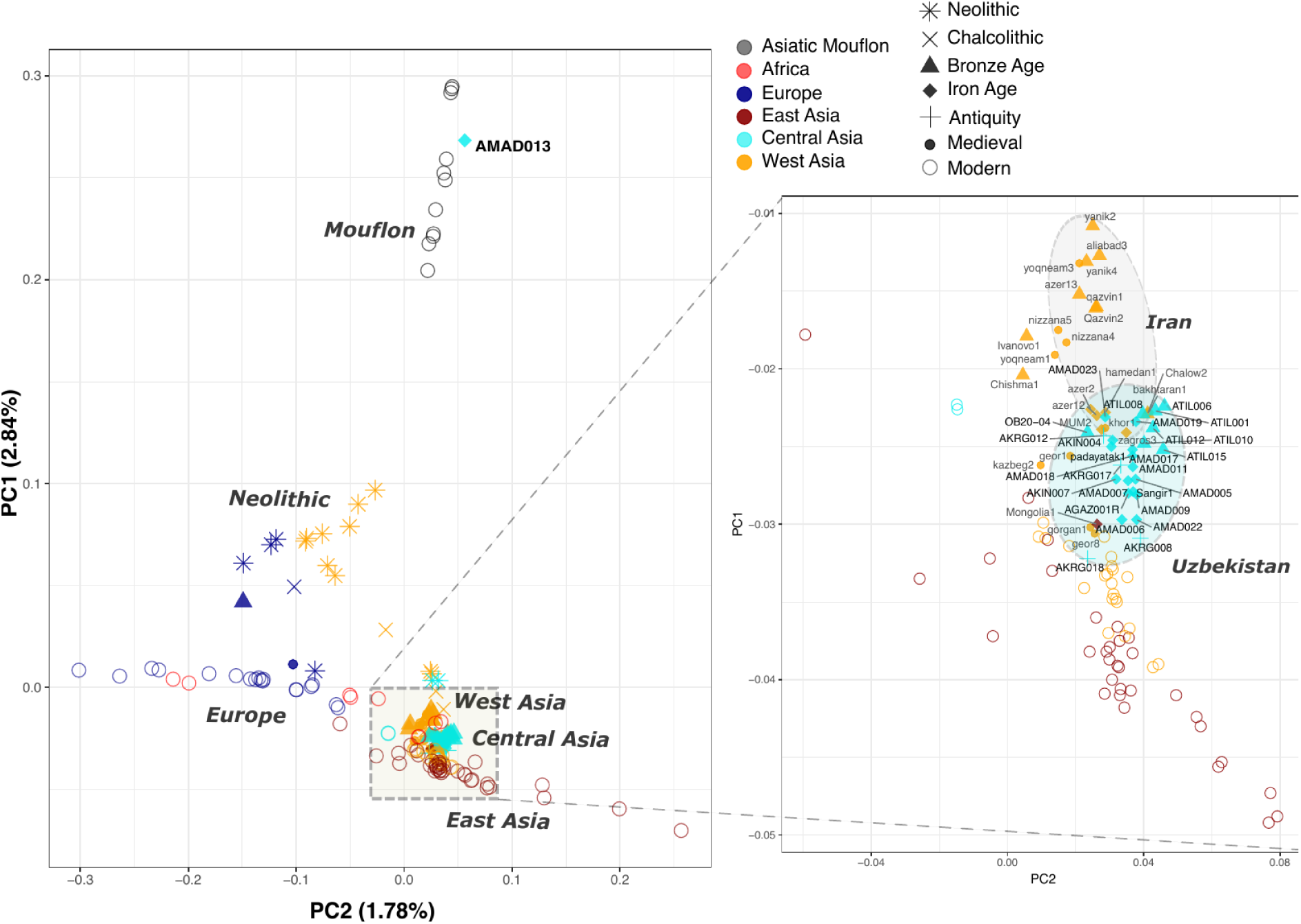
Principal component analysis of modern domestic sheep and Asiatic mouflon, with ancient genomes projected onto the main principal components. Colours indicate geographic origin, while shapes indicate chronological assignment. The enlarged view (right) shows the population structure among Asian sheep. Ancient samples from Uzbekistan and Iran are highlighted in the regions shared with the corresponding Asian sheep populations.

### Gene flow analyses

To explore admixture patterns between sheep populations, *D*-statistics were used as implemented in ADMIXTOOLS v.7.0.2. For tests in the form *D*(Outgroup, A; B, C), *D* < 0 indicates gene flow between A and B, while *D* > 0 indicates gene flow between A and C. *D* values were considered statistically significant if *Z*-scores were below −3 or above 3. Significance was calculated using a weighted block jackknife procedure over 1 Mb blocks. For all the tests, the goats were used as an outgroup, and modern sheep were grouped by landrace or breed. Details and reasoning on the five performed tests can be found in the supplementary material.

Furthermore, Admixtools2’s [54] implementation of qpGraph [53] and the find_graphs() function were used to explore admixture graphs for a representative set of ancient groups. First, a pairwise f2 matrix was calculated from genotype data using the settings maxmiss=0.5 and auto_only=FALSE. find_graphs() was run with stop_gen = 10000, stop_gen2 = 30 and plusminus_generations = 10, as suggested in [54]. 500 different seeds for between 0 and 5 migration events were explored. Urial was used as an outgroup to detect potential gene flow from wild Asiatic mouflon. The graph space was constrained to not allow admixture into Asiatic mouflon or Aşıklı Höyük.

## Results

### Dataset

After screening 87 right humeri from six archaeological sites in southern Uzbekistan for DNA preservation, genomic data were generated for 59 individuals. Of these, 24 yielded an average sequencing depth greater than 0.01X, 12 exceeded 0.1X coverage, and four achieved more than 1X coverage. The sequence data exhibited deamination and fragmentation patterns consistent with authentic ancient DNA (table S1). Nine specimens were directly radiocarbon dated to between 2033 and 180 cal BC. The sites have a relatively narrow chronology, giving us confidence that the remaining samples also fall within the reported chronological ranges.

Mitochondrial genome-based taxonomic identification classified three individuals (AGAZ003, AMAD014, and AKRG016) as *Capra sp.* and confirmed 47 individuals as *Ovis* (figure 1 and table S1). The analysis failed to make a taxonomic assignment for nine samples. Additionally, we previously also identified a goitered gazelle (*Gazella subgutturosa*) at one of the sites [55]. Sex determination of the specimens identified as *Ovis* detected 23 females and 23 males, whereas the sex of one individual could not be determined (table S1).

Mitochondrial haplogroup assignment revealed substantial maternal genetic diversity represented by four major haplogroups (table S1). Haplogroups A (n = 9) and B (n = 8) were the most common, while three individuals belonged to haplogroup C and one to haplogroup E. Previous work on sheep from Tilla Bulak and Kurganzol showed similar proportions and diversity of mitochondrial haplogroups, with haplogroup A being more common. Additionally, haplogroup D was reported for Tilla Bulak, and like our results, haplogroup E was found only in individuals from Kurganzol [20]. Haplogroup A is known to be the most common in Asia, where it is found in coexistence with less common haplogroups C, D and E. On the other hand, haplogroup B is predominant in western sheep lineages [4].

The genomes with a depth of coverage of 0.01X were included in the final dataset for downstream analyses. The final dataset includes genomes from 75 ancient sheep, of which 29 are from Central and Eastern Asia. Furthermore, we included short-read sequencing data for 111 modern individuals representing 88 sheep breeds, 21 wild *Ovis* individuals, and 2 goats used as outgroups.

### Population structure and genetic affinities

The PCA reflects the expected sheep population structure, where Asiatic Mouflons and domestic sheep are separated by the principal component (PC) 1, with the Neolithic sheep placed toward the wild sheep. Furthermore, domestic sheep are separated between two poles by PC2, the Asian and European lineages (figure 2). The PCA projection placed the CA BA and IA sheep close to each other and within the Asian genomic variation. They appear similar to BA and IA Iranian sheep, but are generally shifted towards the modern East Asian variation relative to the ancient Iranian samples. In fact, all CA sheep are symmetrically related to the Iranian Chalcolithic (represented by fars3), suggesting that CA BA and IA sheep are largely the descendants of earlier groups from Iran or the Middle East (figure S4).

Interestingly, when contrasting successive CA periods to detect temporal changes, we see a largely symmetrical distribution of the ancient and modern Asian sheep genomes around the diagonal, indicating similar levels of shared genetic drift over time (figure 3a-c). In all cases, published IA genomes from Uzbekistan (Sangir1 and Padayatak1) presented the highest *f_3_* values, followed by those from the BA Steppes (Chishma1), IA Iranian (MUM2 and Azer12), IA Mongolian (mongolia1), and Middle East Medieval (gorgan1 and Yoqneam3). Notably, the Neolithic CA sample OB20-06 consistently obtained among the lowest *f* values.

**Figure 3.**
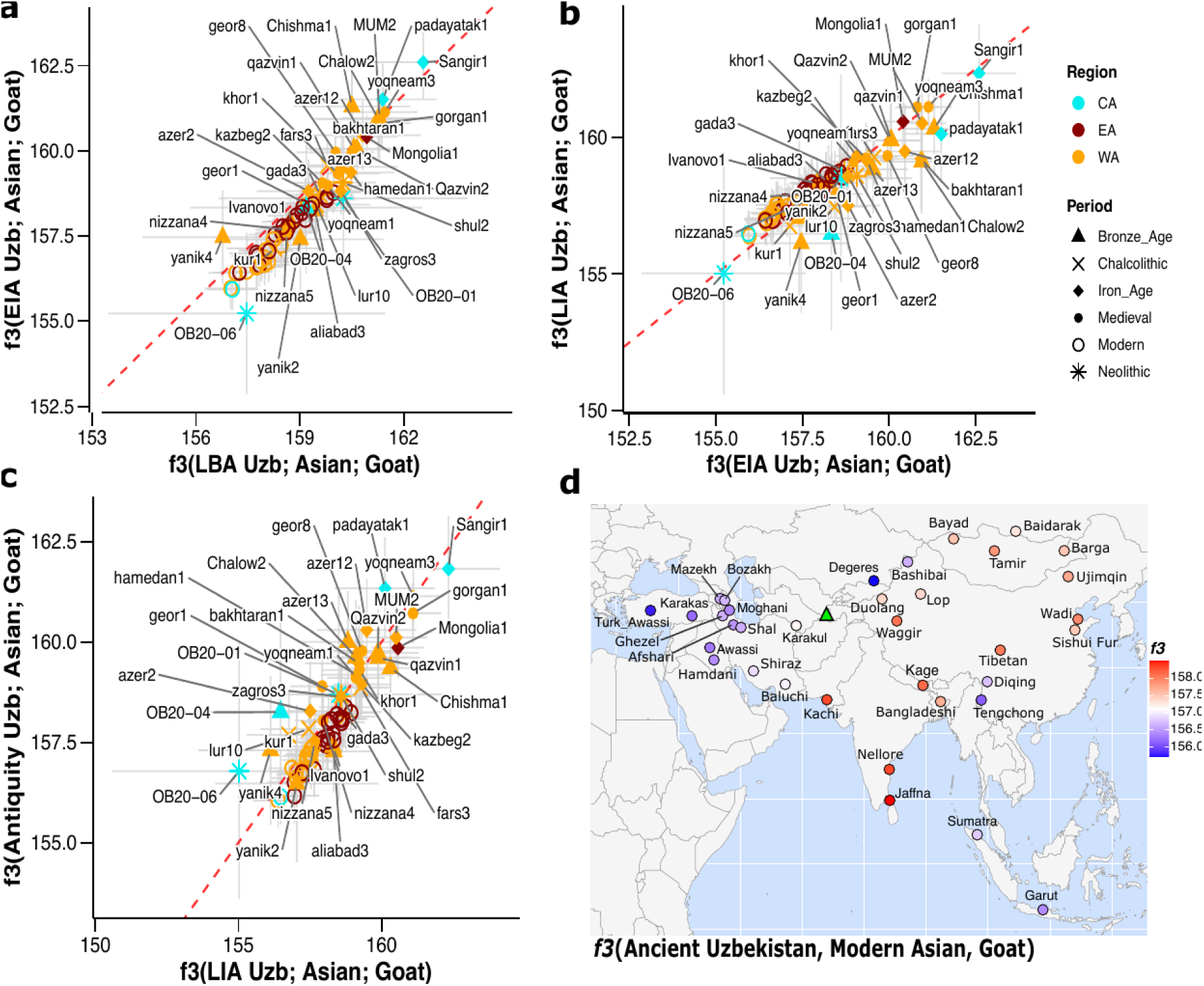
CA sheep genetic affinities. (a-c) Outgroup *f_3_*-statistics results are compared between successive chronological periods (LBA–EIA, EIA–LIA, and LIA–Antiquity). Asian sheep genomes falling along the diagonal show similar genetic affinity to both compared CA populations, whereas deviations from the diagonal indicate higher shared genetic drift with one population relative to the other. Gray bars represent 1.96 standard errors. Labels indicate the ancient genomes. (d) Outgroup *f_3_*-statistics showing shared genetic drift between ancient CA sheep and modern Asian breeds. Approximate geographic origin of sheep genomes is shown on the map. The samples with the highest *f_3_* values are shown in red and the lowest in blue. Ancient CA sheep were grouped as a single population for this analysis and are represented with a green triangle on the map.

Another interesting pattern shown by these *f_3_*-statistics results is that our ancient CA sheep seem to have higher affinity with modern East Asian than West Asian breeds despite the geographic proximity of the Middle East to Uzbekistan (figure 3d). Six East Asian sheep breeds do not follow the same pattern: Garut (GUR), Degeres (DEG), Diqing (DQS), Bashiba (BSB), Sumatran (SUM) and Tengchong (TCS). *D*-statistic analyses showed that these lineages are admixed with modern breeds from Africa, Europe or the Middle East (figure S5).

### Wild-domestic admixture

Genomic analyses of some of the earliest domesticated sheep from Neolithic Aşıklı Höyük in Anatolia revealed that they are a basal population to later lineages, but all later lineages present additional ancestry, likely due to subsequent recruitment from differentiated wild stock [56,57]. To test for even more wild ancestry in ancient Asian sheep, which partly overlap in range with wild *Ovis* species, we performed tests for additional allele sharing between Asiatic mouflon and ancient Asian sheep relative to Neolithic and Chalcolithic sheep from different locations (figure 4). Most of these results showed an excess of allele sharing between Asiatic mouflon and ancient Western Asian sheep, relative to Neolithic and Chalcolithic individuals, and to a lesser extent with ancient CA and East Asian sheep. This pattern is corroborated by admixture graphs showing that ancient Asian groups have ∼10% ancestry from a group closely related to the Asiatic mouflon that is not present in European sheep (figure S6a-f). The overall pattern of allele sharing does not seem to change among BA, IA and Medieval Asian sheep, suggesting some additional introgression from wild groups during the initial eastern expansion but very limited recruitment from wild stock later.

**Figure 4.**
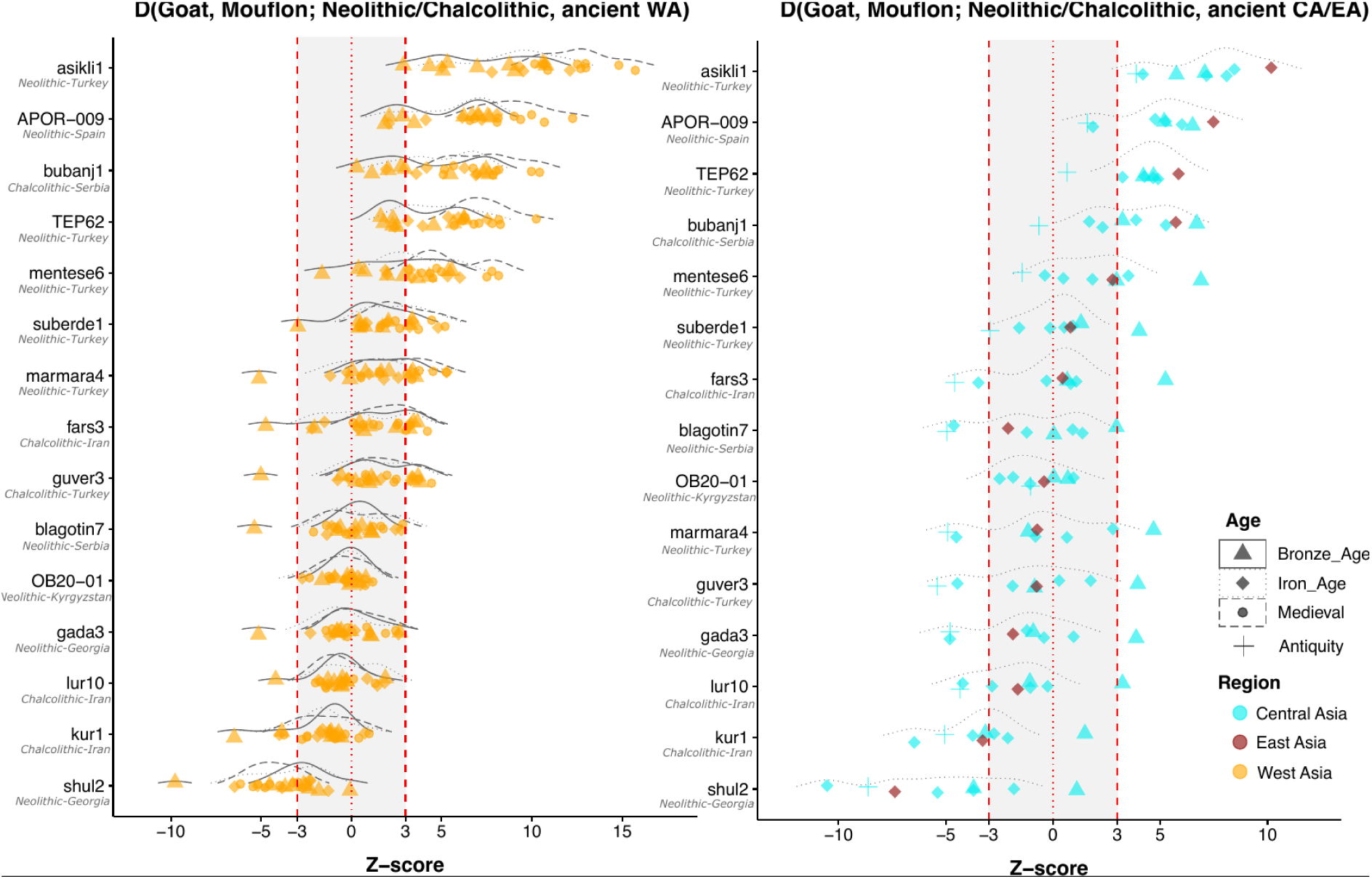
Admixture assessment between Asiatic mouflon and ancient Asian sheep. Plots show the Z-score distribution obtained from *D*-statistics. Points represent the obtained Z-score for each ancient West Asian (WA), Central Asian (CA), or East Asian (EA) sheep when compared with individual Neolithic or Chalcolithic sheep. The left panel shows the results obtained using ancient WA sheep, whereas the right panel shows the results obtained using ancient CA and EA sheep. The vertical dashed lines indicate Z-scores of −3 and +3, corresponding to the significance thresholds. Negative values indicate greater shared genetic drift between Asiatic mouflon and the Neolithic/Chalcolithic when compared to other ancient sheep, while positive values indicate greater shared genetic drift between Asiatic mouflon and the ancient WA, CA, or EA sheep when compared to the Neolithic/ Chalcolithic individuals.

### No substantial gene flow from Steppe sheep

Tests for gene flow from the Pontic-Caspian Steppe do not provide evidence for a substantial influx into Central Asia, in contrast to what has been observed for Europe. Most *D*-statistic tests did not provide statistically significant evidence for gene flow between the Steppe sheep and the ancient CA sheep (table S3). The comparison between the BA and EIA populations yielded the highest *Z*-score (*Z* = 2.28 or *p*=0.023), indicating a weak, marginally significant tendency towards allele sharing between the Steppe and EIA populations relative to the LBA. Similarly, the outgroup *f*_3_ statistic identified the Steppe sample Chishma1 as one of the few samples clustering closer to the EIA population than to the LBA population, although the standard errors overlapped the diagonal, indicating that the result is not statistically significant. These observations could be attributed to the closer temporal and geographic proximity of the compared populations and/or a low level of gene flow that cannot be confidently detected with the available data.

### The Asian sheep gene pool through time

To investigate the broader temporal ancestry shifts in Asia, we used the two regions with the most available ancient samples (modern-day Iran and Uzbekistan) and contrasted them with modern sheep breeds from different parts of Asia using *D*-statistics of the form *D*(Goat, modern Asian breed; ancient Iran, ancient Uzbekistan) (figure 5). This allowed us to detect changes in the genetic affinities of the modern Asian sheep genomes compared to different time periods, including the Chalcolithic, BA, IA, Antiquity, and the Middle Ages. Positive *D* values indicate excess allele sharing between modern breeds and the ancient CA population, whereas negative values indicate excess sharing with the ancient Iranian population. Overall, the results indicate progressively stronger affinities between modern Asian breeds and later Iranian populations, a pattern that starts appearing earlier in West Asian than in East Asian populations.

**Figure 5.**
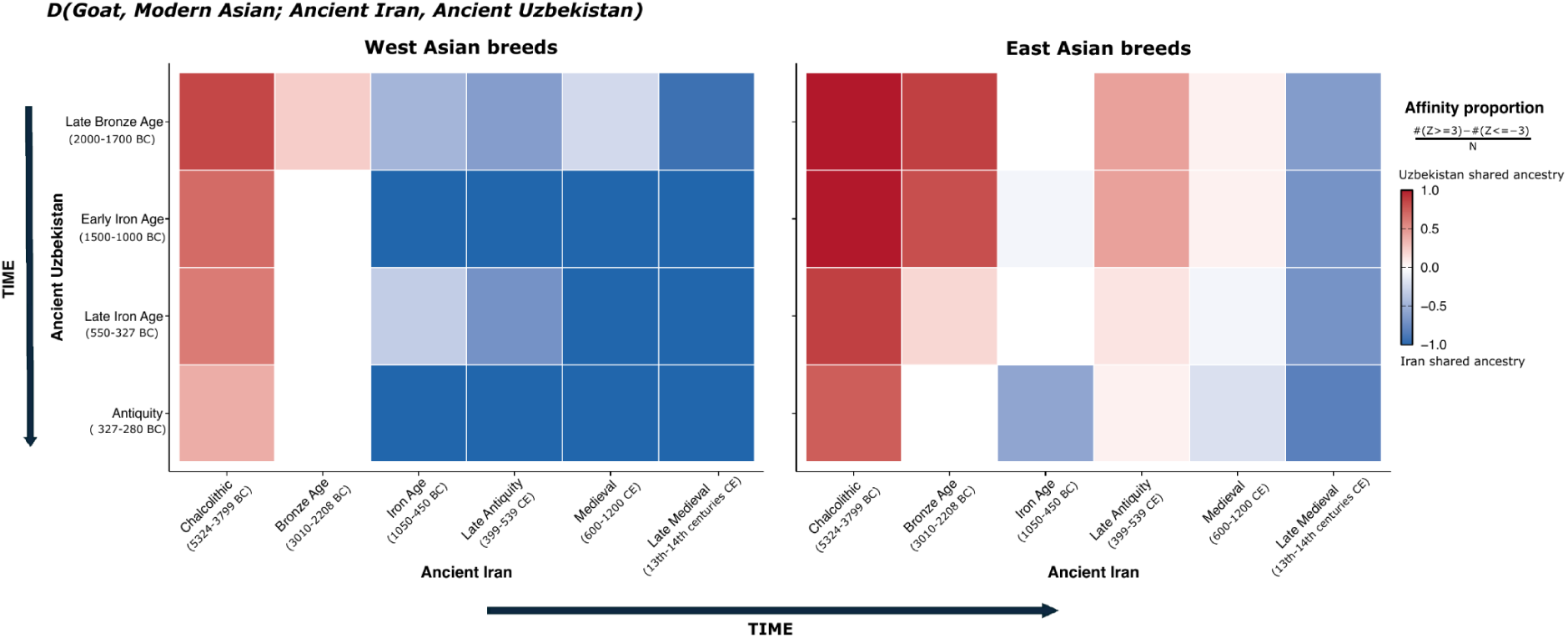
Modern Asian sheep genetic affinity shifts through time. The figure displays the proportion of *D* statistics tests of the form *D*(Goat, Modern Asian; Ancient Iran, Ancient Uzbekistan) with significant results (|Z|>3). Modern sheep were grouped per breed when possible, while ancient samples were grouped by time period. Results for the West Asian breed tests are shown in the heatmap on the left, and for the East Asian breeds on the right. The red colour indicates stronger allele sharing between modern breeds and ancient Uzbek sheep, while blue indicates stronger allele sharing with ancient Iranian sheep.

When early Iranian populations (Chalcolithic and BA) are compared with the earliest available ancient genomes from Uzbekistan (LBA and EIA; figure 5), most modern Asian breeds display stronger genetic affinity to the Uzbekistan populations. This pattern is particularly pronounced in East Asian breeds, whereas Western Asian breeds generally show weaker positive values or non-significant results. The latter is particularly pronounced for sheep breeds from Turkey and Iraq that may have other Western Eurasian-related ancestry (figure S7; table S4). In contrast, when using Iranian populations from the IA onwards, we see stronger allele sharing between them and modern West Asian breeds than with any temporal group from Uzbekistan. This pattern suggests that ancestry represented by IA Iranian sheep contributed substantially to the genetic makeup of later Western Asian breeds. The change seems more gradual for Eastern Asian breeds, mainly because South Asian and Tibetan sheep genomes display the most positive values, suggesting a stronger connection to the genetic makeup of CA sheep (figure S7; table S4).

Finally, the comparison with the Late Medieval Iranian population mostly yields significantly negative *D*-statistics, indicating excess allele sharing between almost all modern Asian breeds and the Late Medieval Iranian population instead of the Uzbekistan sheep genomes (figure 5). Again, this pattern is particularly evident among Western Asian breeds and suggests that the Medieval sample gorgan1 captures a lineage that is particularly well represented among modern West Asian sheep. Interestingly, the modern sheep genomes that consistently yield non-significant results in this set of tests belong predominantly to South Asian populations from India, Bangladesh, Sri Lanka, Pakistan, and Nepal. Together with the Tibetan sheep (SAB), these populations frequently exhibit affinity patterns that differ from those observed in other Asian breeds (e.g. table S4). This suggests that South Asian sheep may have experienced a distinct demographic history, potentially involving the persistence of ancestry components that are less affected by the frequent Iranian-related shifts observed in Western and parts of Eastern Asia.

## Discussion

### Long-term population continuity in Central Asian sheep

Genomic data from LBA, IA and Antiquity sheep from Uzbekistan indicate a long-term genetic continuity despite significant cultural transitions in the region. Specifically, during the BA and IA, Central Asia is known to be one of the most important crossroads of the Ancient World, playing a key role in the formation and development of cultures and societies [19,58].

Particularly for southern Uzbekistan, the archaeological record indicates diverse cultural influences through time. For example, from the BA onwards, the region shows intense interaction with the Steppes [59–62]. After the collapse of the BMAC, the IA Yaz Culture emerged in the region, possibly associated with the sedentarisation of Indo-Iranian nomadic groups [21,61,63]. Around 550 BC, at the end of the IA, the Achaemenid Empire rose in today’s Iran, and rapidly reached neighbouring regions, fully integrating southern Uzbekistan into the empire’s administrative structure [64]. Finally, in ∼330 BC, Alexander the Great conquered the Achaemenid Empire, establishing Hellenistic rule in Bactria [21,65].

Given this historical context, the lack of evidence for significant genetic turnover in Uzbekistan sheep populations seems unexpected. Genetic studies have suggested that Asian sheep are, overall, relatively homogeneous [3]. After the first Neolithic sheep expansion, a secondary BA wave, probably associated with improved breeds from Southwest Asia, seems to have replaced most of the Neolithic ancestry [5,10–12]. Our results support this scenario by showing a closer affinity of our ancient CA sheep to the Iranian Chalcolithic sample fars3 than to any other Neolithic sheep genomes, including those from Kyrgyzstan. Therefore, the results indicate that the BA, IA, and Antiquity Uzbekistan sheep genetic origin likely emerged primarily from Chalcolithic-Early Bronze Age Middle Eastern sheep lineages.

In Europe, an expansion of Pontic-Caspian steppe sheep replaced about half of the ancestry in Late Neolithic and BA sheep, which has been proposed to be associated with a spread of improved wool sheep [3,45]. Despite the known influence of Pontic-Caspian human migrations into eastern Uzbekistan during the BA [66], we did not find evidence for a similar extent of Steppe gene flow in the CA sheep. This could either reflect a proportionally lower contribution of Steppe sheep to the CA gene pool or a limitation in detecting such gene flow. The compared ancient Steppe and CA genomes come from geographically close regions and similar periods of time, resulting in a lower genetic differentiation between them than between European and Steppe sheep, and reducing the power to find a clear migration signal. Furthermore, the high human mobility during the BA in Central Asia, involving multiple nomadic groups within the surrounding regions, and the known long-distance trade systems could have regionally prevented the genetic differentiation of distinct sheep populations. Alternatively, considering that eastern and western Steppe expansions appear to have left similar traces in the human gene pool, it is possible that the livestock involvement in these expansions was different.

Nevertheless, the observed genetic continuity during the two millennia covered by our dataset does not imply that sheep populations remained static over time or that long-distance exchanges never occurred; rather, it indicates that such processes were gradual and are difficult to detect in the absence of introductions from highly differentiated genetic sources.

### Temporal shaping of the Asian sheep gene pool

The newly generated data also provided the opportunity to explore broader evolutionary aspects of Asian sheep. First, we see that Asian sheep received additional genetic ancestry from Asiatic Mouflon, both relative to the first managed sheep from Aşıklı Höyük and relative to European Neolithic groups. As our analysis did not reveal substantial temporal or geographic differences in the amount of additional wild ancestry, we suspect that the interbreeding happened as part of the initial eastern expansion. However, the genetic data alone cannot provide insights into whether this involved intentional recruitment of wild animals or unintentional crossing events between domestic herds and wild animals.

Furthermore, the genetic affinity results showed that ancient CA sheep share more genetic drift with modern East Asian breeds than with any WA breeds, suggesting that the foundation of East Asian breeds could be related to the BA sheep wave, in agreement with previous studies about East Asian sheep diversity [12,15,16]. East Asian breeds sharing ancestry with our ancient CA sheep also indicate a relatively long population continuity in the East Asian gene pool. Additionally, we found that some South and Southeast Asian modern sheep breeds have a unique recent history with introgression traces from western breeds, mainly from Africa and Europe (figure S5). Previously, TCS sheep were reported as probably admixed based on PCA results [15]. Also, cytochrome b phylogenetic results suggested that the GUR sheep are related to European breeds [67]. Here we confirmed that these breeds and DEG, DQS, BSB and SUM sheep show admixture signals with the western lineages.

Finally, temporal ancestry shifts in Asian sheep comparing modern breeds with ancient Uzbek and Iranian sheep populations revealed a progressive increase in genetic affinity between modern Asian breeds and IA, Late Antiquity, and Medieval Iranian populations (figure 5). The results support the BA ancestry of modern Asian sheep breeds, as modern populations showed higher genetic drift sharing with BA CA populations than with Iranian Chalcolithic sheep, or symmetrical genetic drift sharing when compared with BA Uzbek and Iranian populations. A pronounced shift toward Iranian affinity was observed from the IA onwards, particularly among Western Asian breeds. This pattern suggests that substantial genetic differentiation between regional sheep populations may have occurred during this period, potentially associated with intensified breeding practices in the Middle East. Archaeological evidence suggests that around 1000 BC, a wider range of wool colours appeared, as well as the continuous wool growth feature. Interestingly, industrial dyeing seems to have developed around the same period in the Middle East [13]. Furthermore, the reported sudden increase in body size of Phoenician IA sheep in archaeological sites in the southern Levant has been interpreted as a possible introduction of new breeds at the time [68]. Phoenicians are known for their large-scale dyeing industry centred on the Tyrian purple during the IA [69].

In contrast, the shift toward Iranian ancestry was weaker and more gradual among Eastern Asian breeds. These populations showed a weak affinity shift toward Iranian sheep from Late Antiquity through the Medieval period, suggesting a later and gradual process of genetic influence. The Iranian affinity is stronger and more consistent when compared to the Late Medieval sheep. Previous studies have identified an eastward homogenisation process likely associated with the expansion of fat-tailed sheep breeds, particularly affecting northern Chinese populations. This process has been linked to increased connectivity associated with the Mongol period in the 12th–13th centuries [16]. During the United Mongol Empire (1206-1260) and the four Khanates period (1260-1350), trade flourished in an unprecedented way thanks to a unified ruling system across a vast part of Eurasia. Based on the great importance of trade in nomadic cultures, the Mongol Empire and the subsequent Khanates promoted trade by implementing policies ranging from building infrastructure such as markets and storage facilities, providing security and relaxing policies on religious institutions [70]. The high connectedness across Eurasia during this stable period, also known as *Pax Mongolica*, could facilitate the mobility of sheep breeds with improved features like fine wool or fat tail from the Middle East toward East Asia as part of trade or people’s migration between regions. An example that illustrates this interconnection involving domestic animals, probably including sheep, is the historical records reporting the property of herds in today’s Iran by the Qaghan, the ruler of the Yuan Khanate centred in China in the 1290s [71].

In contrast to Northeast Asian modern breeds, which show a strong and clear genetic affinity with Late Medieval sheep from Iran, the South and Southeast Asian sheep appear to maintain stronger genetic affinities with ancient CA populations, particularly from the BA (figure S7; table S4). This pattern may indicate a reduced influence from the Iron Age–Medieval Iranian lineages as observed in Northeast Asia, suggesting distinct demographic trajectories for sheep populations in these areas. Such differences may reflect regional breeding preferences; for example, sheep breeds from India still keep a kempy coat, likely due to a lower wool demand in tropical climates [13], and South Asian breeds predominantly present a thin-tailed phenotype [15,72]. Previous studies have suggested that South Asian sheep populations derive substantial ancestry from early Middle Eastern domestic sheep dispersals, potentially dating back to the BA [12]. This early connection may explain the strong affinity observed between modern South Asian breeds and our ancient CA sheep genomes. Consequently, our sequenced CA sheep would likely belong to a thin-tailed sheep-type, predating the fat-tailed expansion that had a substantial effect on shaping more Northern Asian sheep breeds.

## Conclusions

Overall, our temporal genomic analyses indicate that the main ancestry of South Central Asian sheep from the BA to Antiquity is related to Chalcolithic-Early Bronze Age, but not Neolithic, sheep from the Middle East. These results are consistent with a proposed secondary BA dispersal that largely replaced earlier Neolithic sheep lineages across Eurasia. However, broader sampling, particularly of earlier sheep remains across the BA, Chalcolithic and Neolithic, will be necessary to test this scenario. The apparent population continuity in the CA sheep genomes from the LBA to Antiquity may be explained by the low genetic divergence among populations in the region, which likely shared a recent common ancestor with BA Middle Eastern sheep, together with the high mobility of pastoral groups across Central Asia and long-distance trade. Intensive breeding practices in the Middle East during the IA may have subsequently given rise to genetically differentiated lineages, such as those with fat tails, or improved wool that later spread eastward, particularly during the Medieval period, predominantly influencing Northeastern Asian sheep populations. Despite the limited availability of ancient genomes from other parts of Asia, our findings highlight the deep interconnectedness of human and livestock histories and demonstrate the value of temporal genomic data for reconstructing the complex demographic history of domestic sheep. Future studies including temporal sampling from broader geographic areas across Asia will be essential to understand regional demographic processes, distinguish local evolutionary dynamics, and refine our knowledge of the genomic diversity of domestic sheep over time.

## Acknowledgements

This work was supported by a grant from Carl Tryggers Stiftelse för Vetenskaplig Forskning (CTS 18:129) to A.E.R.S., O.S. and T.G., a postdoctoral fellowship from the Sven och Lilly Lawskis fond för Naturvetenskaplig forskning to G.H.-A., a grant from The Royal Physiographic Society of Lund (Nilsson-Ehle Endowments) to A.E.R.S., and a grant from the Swedish Research Council Vetenskapsrådet (2017–05267) to T.G. Sequencing was performed by the SNP&SEQ Technology Platform in Uppsala. The facility is part of NGI Sweden and the Science for Life Laboratory. The SNP&SEQ Platform is also supported by the Swedish Research Council and the Knut and Alice Wallenberg Foundation. The computations and data handling were enabled by resources in projects NAISS 2023/23-649, NAISS 2023/22-1053, NAISS 2024/22-851, NAISS 2024/22-1281, UPPMAX 2025/2-389, UPPMAX 2025/2-425, UPPMAX 2025/2-467 provided by the National Academic Infrastructure for Supercomputing in Sweden (NAISS) at UPPMAX, funded by the Swedish Research Council through grant agreement no. 2022-06725. The joint Uzbek-German excavations of Molali, Kurganzol and the Bandikhan sites were funded by the Eurasia Department of the German Archaeological Institute, Berlin, Germany. The work at Tilla Bulak was sponsored by the Gerda Henkel Foundation, Düsseldorf, and LMU Munich. We thank everyone involved in the excavations for their contributions.

