## Supplementary Text for "Genomic characterisation of long-term continuity in ancient Central Asian sheep from the Bronze Age to Antiquity"


### *Supplementary Methods*

#### Description of archaeological sites

1) The settlement of Tilla Bulak is located 20 km wsw of Sherabad (37.71105°N, 66.80059°E), close to the Turkmen and Afghan borders, about 850 m above sea level. The settlement was founded in the early phase of the Late Bronze Age (c. 1950 BC) and belongs to the regional “Sapalli” group of the Bactro-Margiana Archaeological Complex (BMAC). The site was abandoned between 1800 and 1750 BC. It extends over an area of about 0.4 ha. Two major building phases were differentiated. Due to a catastrophic fire in the 19th century BC, organic remains, especially botanical and faunal material, were exceptionally well preserved from the first occupational phase. Excavations were carried out between 2007 and 2010 by a joint team from the Institute of Near Eastern Archaeology, Ludwig Maximilian University of Munich, the Tocharistan expedition of the National Institute of Fine Arts in Tashkent, and the University of Termez (Kaniuth 2016; 2021).

2) The Molali (or Mollali) settlement lies around 9 km north-west of Shurchi town in the Surkhandarya county of Southern Uzbekistan at N 38º 04.26', E 67º 41.99' and 490 m above sea level (a.s.l.). It is the eponymous site for the last phase of the BMAC, also known as Oxus Civilisation, Greater Khorasan Culture or, only used in Uzbekistan, Sapalli Culture. This culture is distributed over large parts of southern Central Asia, including modern Afghanistan, Iran, Tajikistan, Turkmenistan and Uzbekistan. The site, discovered in 1970, was re-studied by an Uzbek-German team from 2012 onwards (Sverchkov & Boroffka 2015). This recent research documented a large settlement, with parts of a round citadel of about 60-65 m in diameter and 2 m of stratigraphy, classified into 3 main construction phases, all built with unfired mud bricks. Besides the main mass of finds consisting of pottery and animal bones, some metal and stone jewellery elements were recovered. The dominant ceramics of BMAC type are complemented by some elements indicating contacts with the steppe Begazi-Dandybay culture and the Culture of Archaic Dehistan in northeastern Iran and southwestern Turkmenistan. Several radiocarbon dates place the life of the settlement between 1550 and 1450 BC.

The Bandikhan (also spelt Bandixon) microregion is a settlement oasis just south of the Baysun (also spelt Boysun) Basin, in the Surkhandarya county of Southern Uzbekistan. It is around 40 km southwest of Molali. Here several settlements ranging from the Bronze Age (BMAC) to the Medieval Period had been discovered in the 1970s in the area of the pre-montane fan of the Urgulsay (named Kofrun further north in the Baysun Basin) stream. A joint Uzbek-German expedition re-excavated several of these from 2005 to 2018, of which Majdatepa, Gazimullahtepa, Bektepa and Kindyktepa are relevant to this study (Rtveladze 2007; Sverchkov & Boroffka 2007; Boroffka 2009; Boroffka 2010; Boroffka & Sverchkov 2019):

3) Majdatepa (formerly site Bandikhan I) lies on the south-western edge of the modern locality of Bandikhan at N 37º 50.58', E 67º 21.55' and 455 m a.s.l. north (right bank) of the modern course of the Urgulsay. The site consists of a citadel, today occupied by a modern cemetery, and a lower surrounding mound, where a trench of 10 x 20 m was opened. More than 3 m of cultural layers were identified,

divided into 8 building levels, mostly with mud-brick architecture. Culturally they belong to the Yaz I culture (named after a site in the Margiana region of Turkmenistan) of hand-made painted pottery, except for the uppermost layer which belongs to the Yaz II culture and yielded only ephemeral building traces and pits. Large quantities of ceramics and animal bones, metal and stone objects were documented. Besides the dominant Yaz I materials, with possible connections to other cultures with painted pottery from Xinjiang in western China, in the lowest layers elements of the final BMAC could be identified. Casting moulds also document some metallurgical activity at the site. Between the citadel and lower settlement, an irrigation canal derived from the Urgulsay was partly excavated, which, according to coring results, was more than 6 m deep, and documents water management for this period. Several radiocarbon dates show that the settlement was in use between 1400 and 1000 BC.

4) Gazimullahtepa (formerly Bandikhan III) lies around 900 m east of Majdatepa, on the south-eastern edge of modern Bandykhan at N 37º 51' 05.5” E 67º 22' 30.0” and 465 m a.s.l. on the southern (left) bank of the Urgulsay. The site is heavily damaged, partly due to erosion from the Urgulsay, partly due to being used for rubbish deposition. It consists of a citadel mound on the banks of the stream, and a large, apparently unfortified, settlement area to its east and south. A small trench was placed on the citadel, in which the older observations of E. Rtveladze could largely be confirmed – 9 layers were identified, which can be attributed to 4 building levels. The ceramics are characteristic of the Yaz II period, for which several radiocarbon dates give a period of ca. 800-400 BC.

5) Bektepa (formerly Bandikhan II) at N 37º 51.58', E 67º 21.55' and 455 m a.s.l. and Kindyktepa at N 37º 51.12', E 67º 21.44' and 455 m a.s.l. both lie a few hundred metres north of Majdatepa. They belong to a single archaeological site, Bektepa being a rectangular fortress of ca. 100 x 100 m in size in the southwestern corner of a larger rectangular settlement, which was probably originally provided with a surrounding wall. The small compact mound of Kindyktepa, of ca. 30 x 25 m ground plan, lies in the northeastern corner of the settlement and was identified as a single monumental building, interpreted as an early Zoroastrian fire-temple. Both sites show a lowest layer, in which few ceramics indicate traditions of the Yaz I and/or II period. The fortress and the temple functioned mainly during the Yaz III period, generally associated with the inclusion of this region into the Achaemenid Empire. They were both given up before the appearance of Greek-style pottery associated with the campaigns of Alexander the Great in Bactria in the years 329-328 BC and may have historically been left due to these events. Several radiocarbon dates fall into the so-called Hallstatt calibration plateau, and therefore do not give useful chronological details, although some appear a little too old.

6) Kurganzol lies ca. 12 km south of the Baysun town (also spelt Boysun) in the intramontane Basin of the same name, in the Surkhandarya county of Southern Uzbekistan. It is positioned at N 38º 05' 44.5”, E 67º 11' 02” and 924 m a.s.l., around 30 km north of the Bandikhan group of monuments (Sverchkov 2013; Sverchkov & Boroffka 2019). The site, excavated between 2003 and 2008, consists of a round fortress on the edge of a precipice above the Kofrun (further downstream named Urgulsay). It has an inner diameter of ca. 30 m, with 6 exterior round towers protecting the side towards the plateau. In front of the fortress a village existed, which had largely been destroyed by agriculture before excavations began. Three construction stages could be documented. There was no previous settlement at the site, so that it must be considered a Greek foundation, and it was presumably left some time peacefully after having fulfilled its role as rearguard for Alexander’s campaign. The ceramics are dominantly of Greek-inspired wheel-made shapes. Some hand-made pottery can be explained by the presence of a local population in the village near the fortress. Besides this, the butchering of horses for meat may indicate “Scythian-Massagetae” mercenaries from the steppes, known to have served in Alexander's campaigns from written sources. Initially the site was dated by radiocarbon analysis of a sample from a juniper wood beam to the wide span of 520-370 BC, also falling into the so-called Hallstatt calibration plateau.

During the later excavations a massive wooden post, with preserved bark, could be recovered from a central building, and the cutting of the tree was dated to 328 BC, fitting very well with the historical written sources of Alexander the Great's campaigns in Bactria. Possibly an old wood effect or reservoir effect accounts for the older radiocarbon dating results of the other charred beam.

### DNA extraction and sequencing

87 right humerus bone fragments were cleaned using a 3.0% (w/v) sodium hypochlorite solution and UV-irradiated water. These bone fragments were mechanically cleaned using a Dremel drill, and then, after the cleaning steps, a fresh set of drills was used to collect approximately 150 mg of bone fragments from each specimen (table S1). DNA was extracted from these samples following the methods in Rohland et al. 2018. All these procedures were performed at the ancient DNA facility at the Department of Organismal Biology, Uppsala University. Blunt-end, double-stranded Illumina DNA sequencing libraries were prepared as described by Meyer & Kircher (2010) for 59 samples from which DNA was recovered, and the product between each step was cleaned using Sera-Mag SPRI SpeedBeads (ThermoScientific) in 18% PEG-8000. These libraries were double-indexed and sequenced on NovaSeq 6000 Illumina DNA sequencer machines at the National Genomics Infrastructure (NGI), SciLifeLab, Uppsala, Sweden.

### Radiocarbon dating

Nine specimens from seven different archaeological sites were chosen to be radiocarbon dated. For each bone fragment, ~980 mg of material was sent to the Tandem Laboratory, Uppsala University, for direct radiocarbon dating. There, the bone fragment surfaces were mechanically cleaned by scraping, then ultrasonically cleaned in boiled, distilled water (pH 3), and ground in a mortar. After that, a solution of 0.8 M HCl was added and stirred for 30 minutes at 10ºC. Distilled water (pH 3) was added to the insoluble fraction, which was heated and stirred for 8 hours at 90ºC. The resulting soluble fraction, which contains most of the organic fraction, was $^{14}C$-dated in the accelerator, combusted to $CO_2$, which is graphitised using an Fe-catalyst reaction. The resulting dates were calibrated using IOSACal v.0.4.1 (https://zenodo.org/records/1243291), using atmospheric data from the IntCal20 Northern Hemisphere atmospheric calibration curve (Reimer et al., 2020) (table S1).

### Data processing

The nf-core/eager v.2.4.7 pipeline (Yates et al., 2021) was used for processing the generated sequence reads. In brief, the pipeline includes: (i) trimming of the sequence adapter as implemented in AdapterRemoval v.2.3.2 (Schubert et al. 2016), discarding sequences shorter than 30bp, and using the default sequence quality parameters; (ii) reads alignment to the domestic sheep reference genome (ARS-UI_Ramb_v2.0) using the BWA v.0.7.17 *aln* algorithm (Li & Durbin, 2009) with the following conditions: disabling seed use, allowing a fraction of 1% missing alignments, and a maximum number of open gaps of 2; (iii) filtering of unmapped reads and reads with mapping quality lower than 30 using samtools v.1.12 (Li et al., 2009) (iv) PCR duplicates removal as implemented with Picard's MarkDuplicates v.2.26.0 (https://github.com/broadinstitute/picard); (v) Nucleotide misincorporations and DNA fragmentation estimates using DamageProfiler v.0.4.9 (Neukamm et al., 2021) with default parameters.

### Taxonomic identification

Exact species identification of bovids from potentially fragmented and/or processed archaeological samples is not always possible. For that reason, the quicksand v.3.1 (Szymanski et al., 2025) pipeline, designed for taxonomic classification of mammalian mitochondrial DNA in ancient samples, was implemented using the low-coverage genomes in our dataset. The pipeline consists of the following steps: (i) KrakenUniq v.1.0.2 (Breitwieser et al. 2018) taxonomic classification; (ii) mapping classified reads to all available mitochondrial reference genomes at the family level using the BWA v.0.5.10 *aln* algorithm; (iii) deduplication using the bam-rmdup v.0.2 tool (https://github.com/mpieva/biohazard-tools); (iv) masking non-informative mitochondrial regions as implemented in DustMasker (Morgulis et al, 2006).

A reference database was generated using the quicksand-build tool, including all available mitochondrial reference data for the families Bovidae, Cervidea and Moschidae. The pipeline was run on the sequence reads after adapter trimming, excluding reads below a length of 30 bp, and using default parameters. Just the results obtained after applying *FamPercentage* and *ProportionExpectedBreadth* filtering with default values were considered. After mapping to multiple reference genomes, only the species’ genome with the highest number of base pairs covered in the alignment is chosen for the next steps in the pipeline. Depending on the size of the reference genome, as well as the number of mapped reads, the chosen genome does not necessarily reflect the correct species. For that reason, the taxonomic identification was considered at the genus level. The three samples (AGAZ003, AMAD014, and AKRG016) identified as *Capra sp*. were excluded from the population genomic analyses.

### Sex determination

The biological sex of the newly generated ancient CA genomes was identified using the Rx_identifier R script (Mittnik et al., 2016) modified for the sheep karyotype. This tool designates biological sex based on the ratio of sequencing reads mapping to the X chromosome relative to the autosomes, which reflects an XX or XY karyotype. Male specimens are identified when the upper bound of the 95% confidence interval for the estimated ratio is below 0.6, whereas female specimens are identified when the lower bound of the 95% confidence interval is above 0.8. If the sequencing data is insufficient, the assignment is reported as invalid.

### Mitochondrial haplogroup classification

Due to mitochondrial sequences being present multiple times as NUMTs (nuclear mitochondrial DNA segments) across the sheep genome (Féménia et al., 2021), no reads mapping to the mitochondrial genome (CM028731) were retained after mapping quality filtering. In order to recover the mitochondrial genomes of the ancient sheep with at least 1X coverage after running quicksand, nf-core/eager was implemented as before, but using the domestic sheep mitochondrial reference genome NC_001941.1.

Mitochondrial haplogroups were defined using the tool MitoToolPy (Peng et al., 2015), which was designed to analyse mitochondrial DNA of domestic animals, including sheep. First, consensus sequences were generated from the sequence alignments to the mitochondrial reference genome, using ANGSD v0.933 (Korneliussen et al., 2014) *dohaplocall* function. For samples with mitochondrial genome depth of coverage >3X, sites were retained only if they had a minimum coverage of three reads; otherwise, sites with at least 1 read were retained. The following quality-filtering parameters were used: *-minq 20* and *-minmapq 30*. Then, the resulting haplotypes were exported in FASTA format. Sequences were aligned using MAFFT v.7.407 (Katoh & Standley, 2013) G-INS-i algorithm with a global pairwise alignment strategy. Finally, the aligned sequences were used as input in MitoToolPy to analyse the whole mitochondrial genomes (*-r whole*).

### D-statistics

- To evaluate whether ancient CA sheep are genetically closer to the Iranian Chalcolithic sample fars3 than to other Neolithic and Chalcolithic sheep in the dataset, as suggested by outgroup $f_3$ results (figure S2, S3), a set of tests was performed in the form $D$(Outgroup, CA; fars3, Neolithic/Chalcolithic sheep). Each CA period was tested independently.
- The outgroup $f_3$ analyses also showed that the modern East Asian breeds DEG, BSB, DQS, TCS, GUR4, and SUM present a distinct affinity pattern relative to the ancient CA sheep compared with the remaining modern East Asian sheep (figure 3d). To explore whether this pattern is due to admixture with other sheep lineages, $D$-statistics were implemented in the form $D$(Outgroup, sheep lineage; BGE, X), where X represents each tested sample, and Bangladeshi sheep (BGE) were used as the representative of the East Asian sheep lineage. Sheep from Europe, Africa, and Western Asia were grouped into populations for these analyses.
- The tests $D$(Outgroup, Mouflon; Neolithic/Chalcolithic, ancient Asian sheep) were implemented to assess possible recurrent admixture events between Asiatic Mouflon and ancient sheep over time and by region. All Asiatic mouflons in the dataset were grouped as a single population, and each Neolithic/Chalcolithic sheep was compared individually, as well as the ancient Asian sheep.
- In order to test the potential genetic impact of Steppe-related sheep on the CA populations, $D$-statistics were estimated in the form $D$(Outgroup, Steppe; CA1, CA2). The Late BA Russian samples Chishma1 and Ivanovo1 were grouped into a single population, and pairs of temporally adjacent CA populations were compared to test for changes in allele sharing with the Steppe lineage through time.
- Finally, additional tests were used to compare the genetic affinity of modern Asian sheep to ancient CA and Iranian sheep from different archaeological periods to explore possible temporal genetic affinity changes in the modern populations. $D$-statistics were calculated in the form $D$(Outgroup, Modern Asian; ancient Iran, ancient CA). Ancient Iranian sheep from the Chalcolithic, BA and IA were grouped into populations, while the Iranian periods of Late Antiquity, Medieval and Late Medieval were represented by single genomes (MUM2, khor1 and gorgan1, respectively). Modern Asian samples previously identified as admixed were excluded (DEG, BSB, DQS, TCS, GUR4, and SUM).


### ***Supplementary Figures***

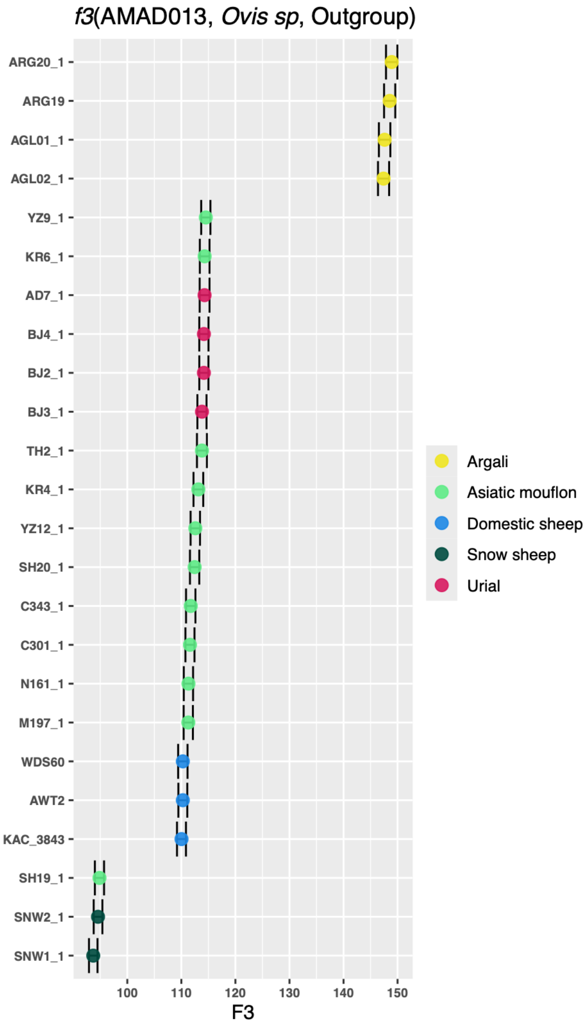


Figure S1. Outgroup $f_3$ statistics assessing the genetic affinity of sample AMAD013. The sample was compared with distinct wild and domestic sheep to confirm its taxonomic identity. The results indicate that AMAD013 has a strong affinity with argali genomes in the dataset, suggesting that the individual can be identified as *Ovis ammon*.

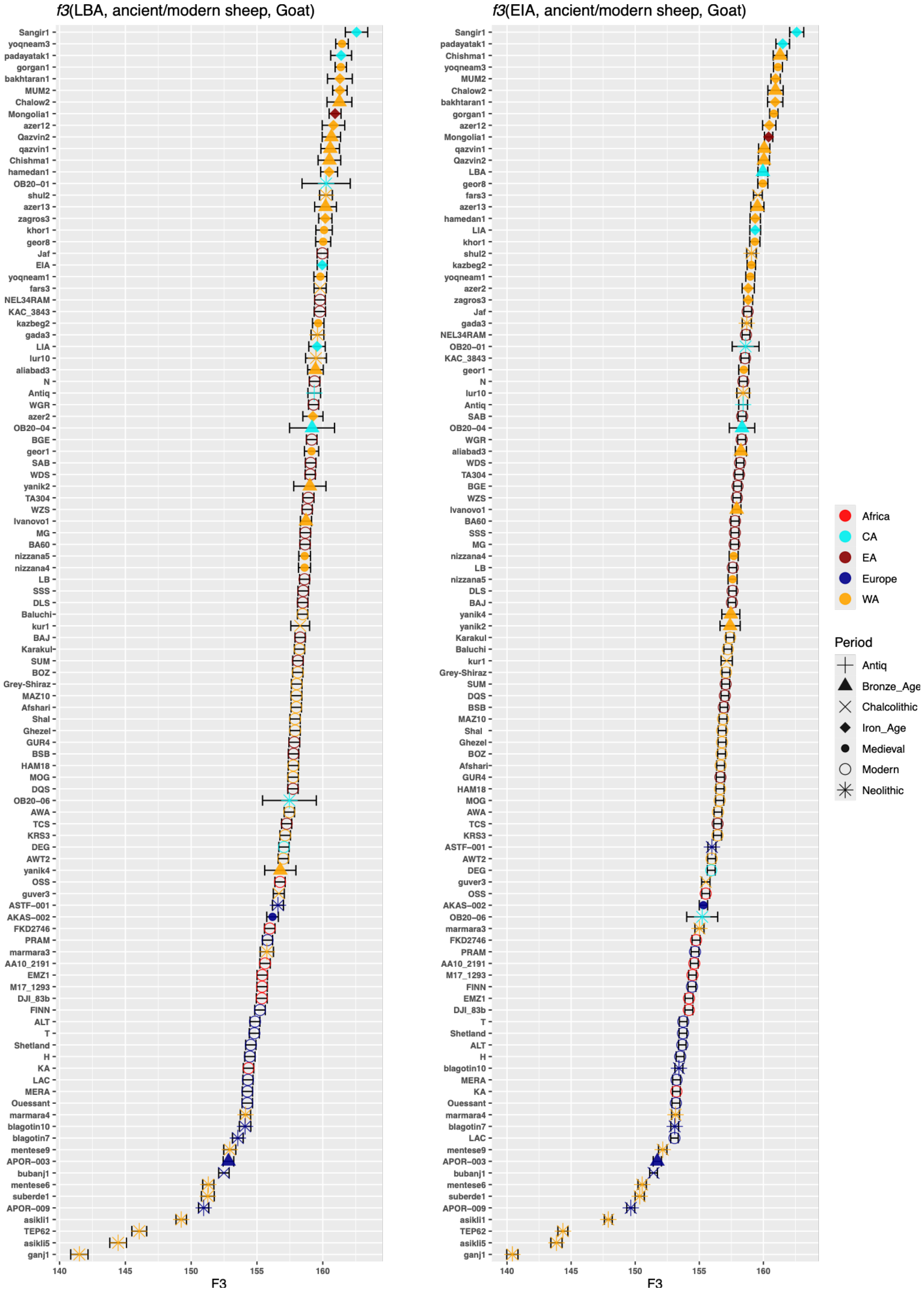


Figure S2. Outgroup $f_3$ statistics tests exploring genetic affinity of the ancient Central Asian (CA) sheep from the Late Bronze Age (LBA) and Early Iron Age (EIA) and the rest of the modern and ancient genomes in the dataset.

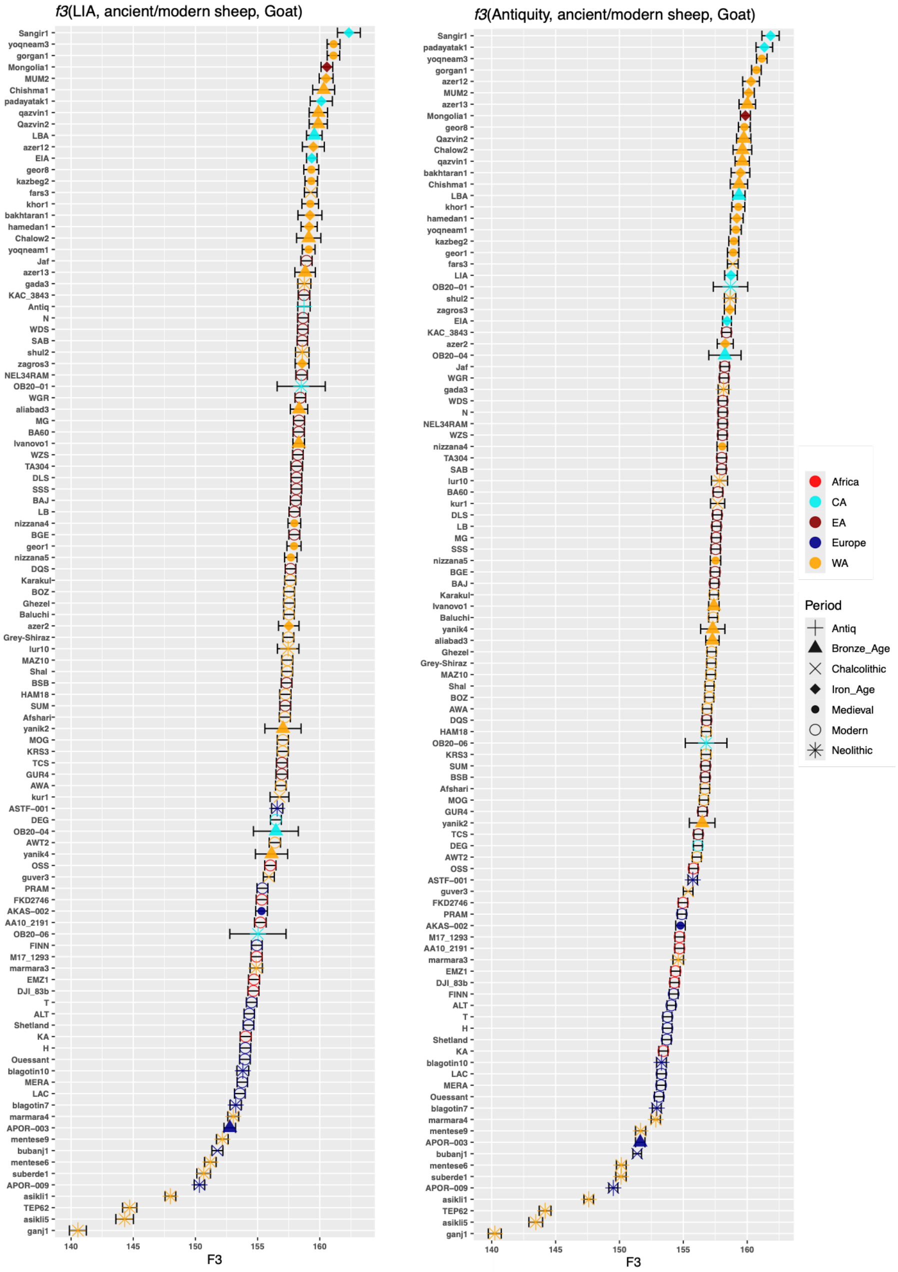


Figure S3. Outgroup $f_3$ statistics tests exploring genetic affinity of the ancient CA sheep from the Late Iron Age (LIA) and Antiquity and the rest of the modern and ancient genomes in the dataset.

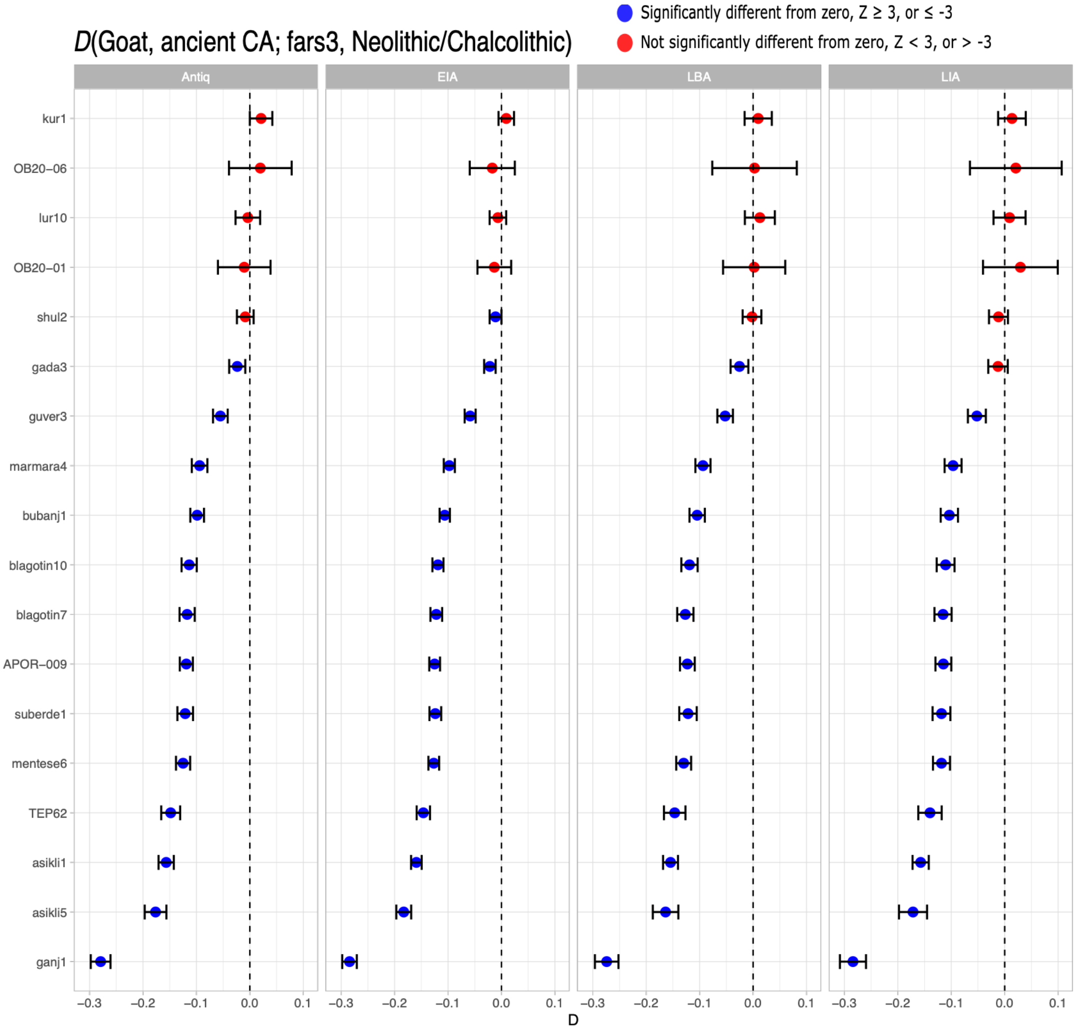



Figure S4. *D*-statistic tests comparing Chalcolithic Iranian sample fars3 and other Neolithic and Chalcolithic samples in the dataset with ancient CA sheep per period. *D* values were considered statistically significant if *Z*-scores were below −3 or above 3. For these analyses, all ancient CA genomes within each period were grouped into a single population.

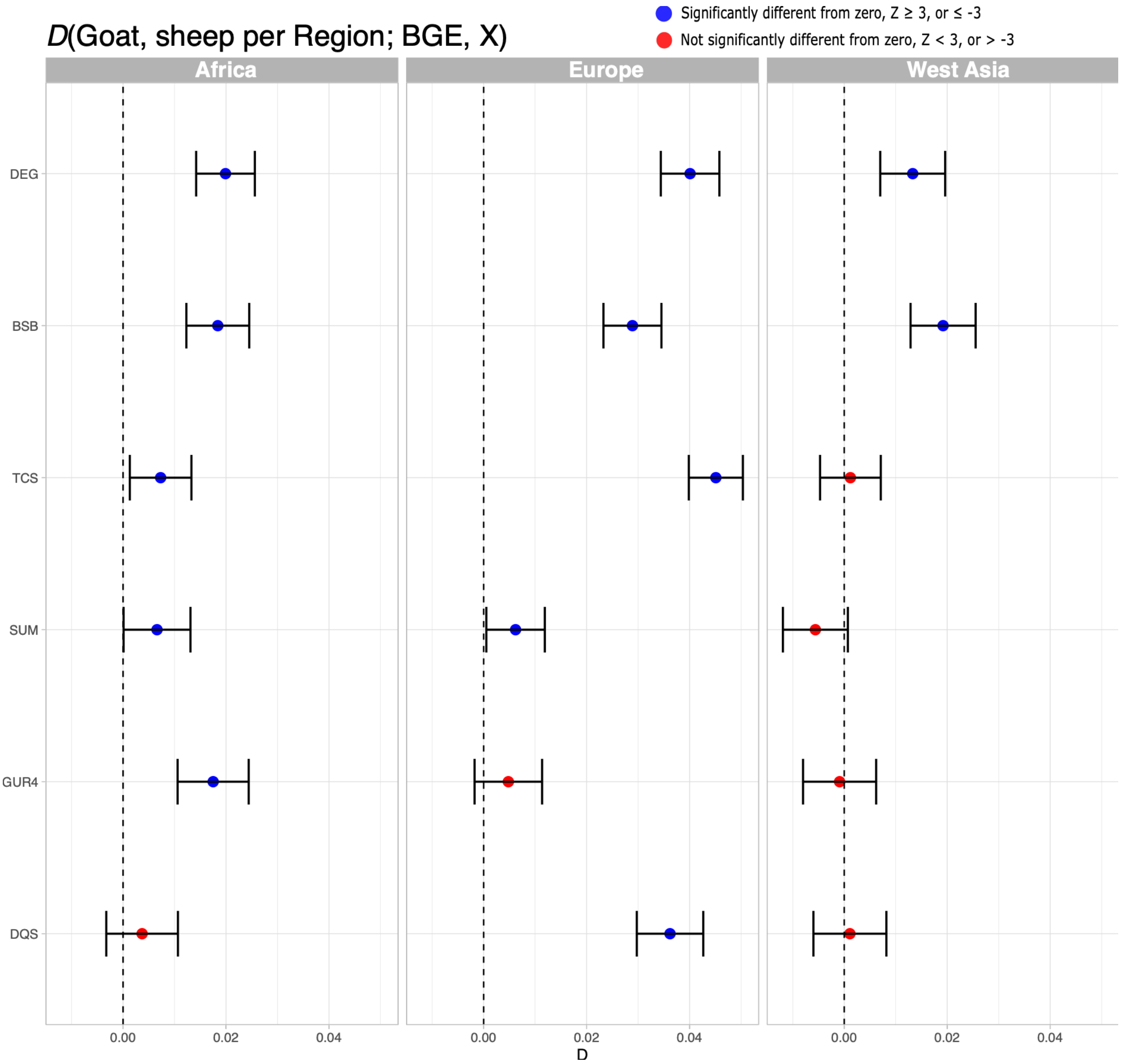


Figure S5. *D*-statistics testing admixture between East Asian breeds that exhibited distinct genetic affinity patterns among East Asian sheep in the outgroup $f_3$ statistics shown in Figure 3d and other sheep lineages. The tests were implemented in the form *D*(Outgroup, sheep lineage; BGE, X), where X represents the tested sheep breeds Garut (GUR), Degeres (DEG), Diqing (DQS), Bashiba (BSB), Sumatran (SUM) and Tengchong (TCS). Bangladeshi sheep (BGE) were used as the representative of the East Asian sheep lineage, and sheep from Europe, Africa, and Western Asia were grouped into single populations for these analyses.

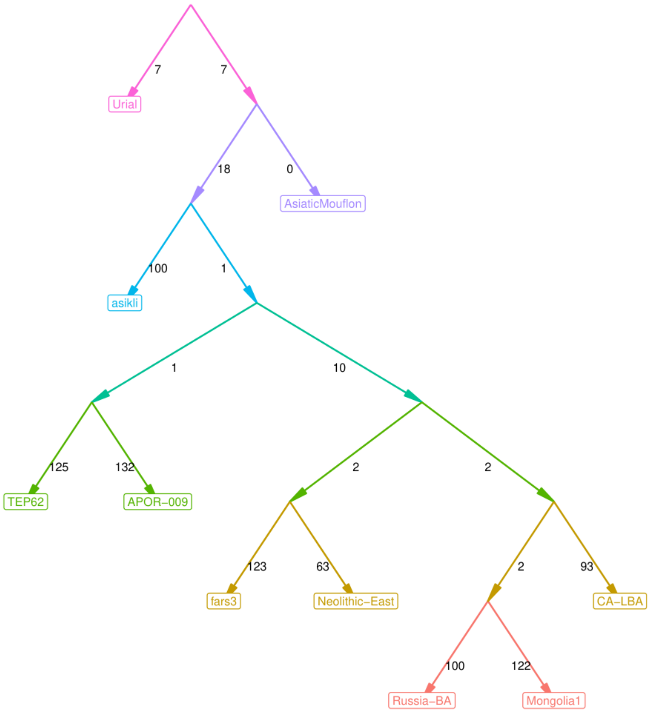


Figure S6a. Best-fitting admixture graph reconstructed with qpGraph allowing for m=0 gene flow events. Urial was used as an outgroup to test for potential admixture from populations related to wild Asiatic mouflon. The graph space was constrained to not allow admixture into Asiatic mouflon or Aşıklı Höyük.

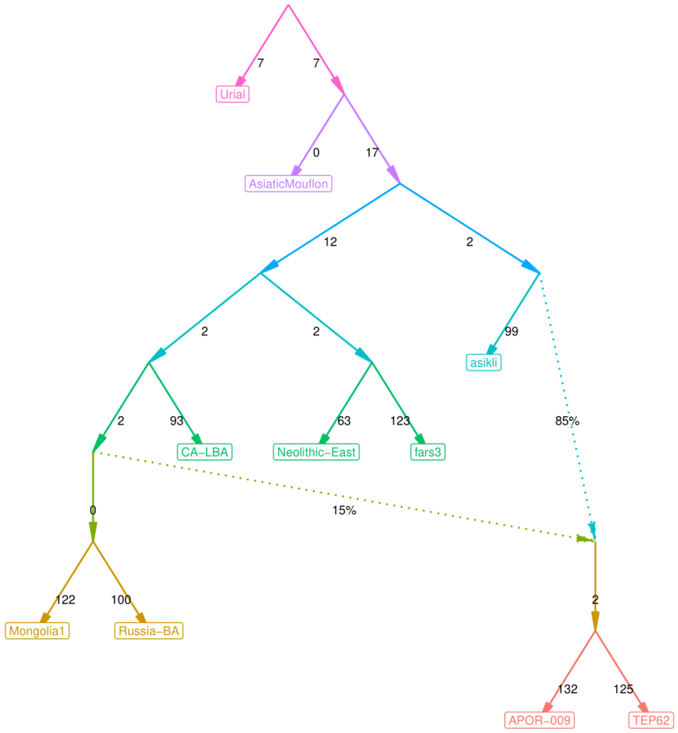


Figure S6b. Best-fitting admixture graph reconstructed with qpGraph allowing for m=1 gene flow events.

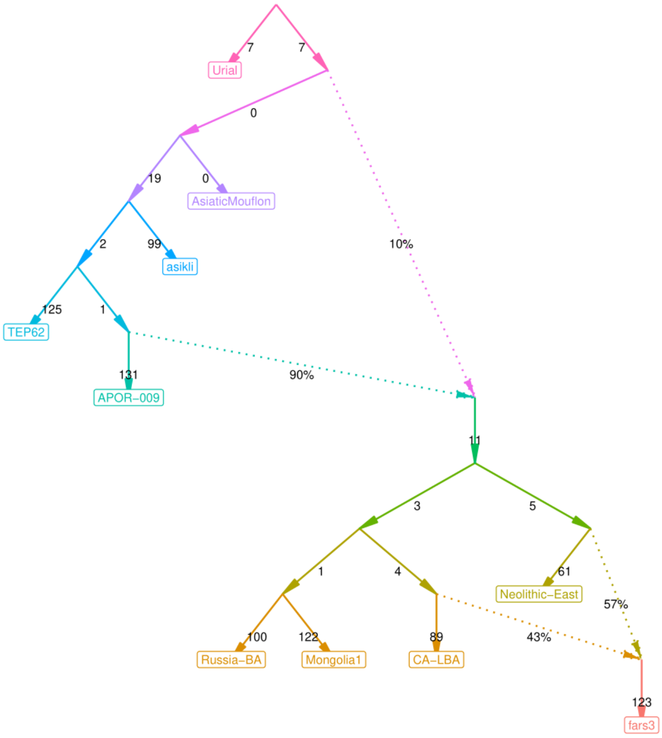


Figure S6c. Best-fitting admixture graph reconstructed with qpGraph allowing for m=2 gene flow events.

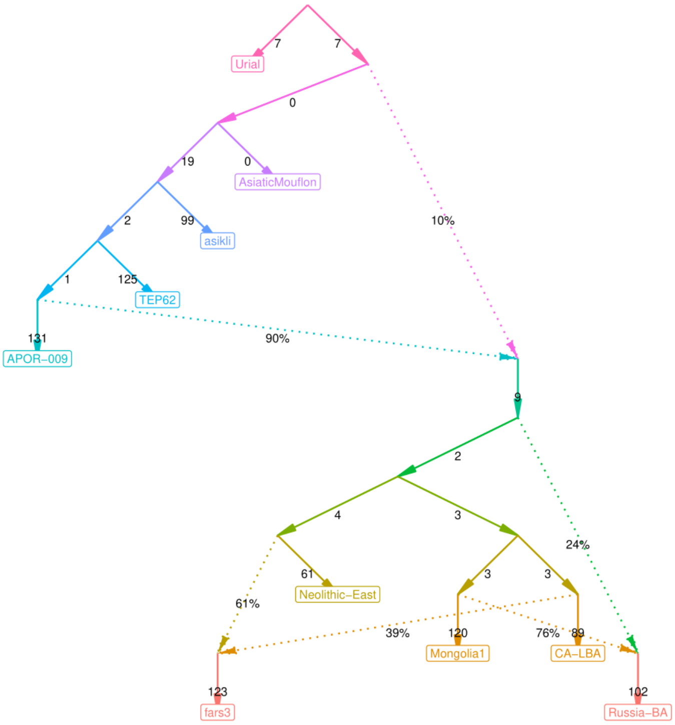


Figure S6d. Best-fitting admixture graph reconstructed with qpGraph allowing for m=3 gene flow events.

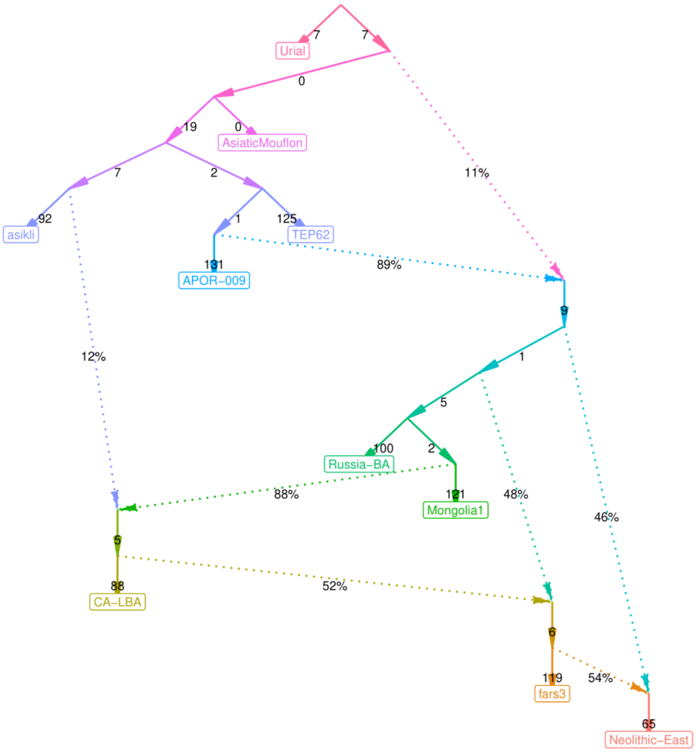


Figure S6e. Best-fitting admixture graph reconstructed with qpGraph allowing for m=4 gene flow events.

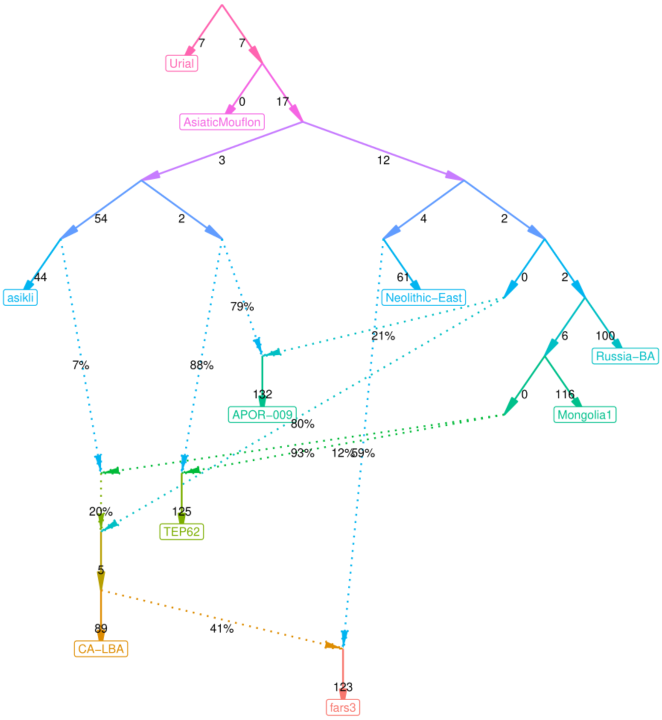


Figure S6f. Best-fitting admixture graph reconstructed with qpGraph allowing for m=5 gene flow events.

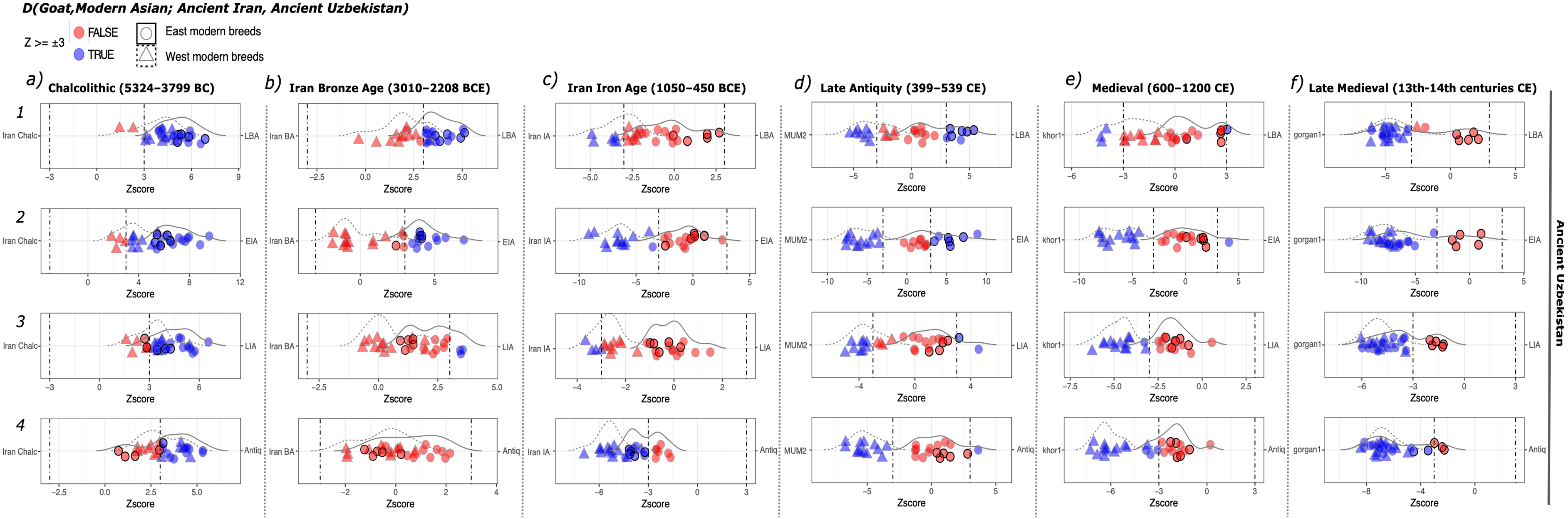


Figure S7. *D*-statistic tests comparing the genetic affinity of modern Asian sheep to ancient CA and Iranian sheep from different archaeological periods. Ancient Iranian sheep from the Chalcolithic, Bronze Age and Iron Age were grouped into populations, while the Iranian periods of Late Antiquity, Medieval and Late Medieval were represented by the genomes MUM2, khor1 and gorgan1, respectively. Each triangle or circle represents the *Z*-score obtained for an individual modern sheep genome tested. Triangles indicate West Asian breeds, while circles indicate East Asian breeds. Density curves are shown for each regional modern sheep group. South East Asian sheep genomes (Jaffna, Nellone, Kachi, Kage and Bangladeshi) are indicated by the circles with black edges.
